# An immune GTPase remodels viral membrane compartments to halt infection

**DOI:** 10.64898/2026.12.14.773793

**Authors:** Alba Herrero del Valle, Caterina Prelli Bozzo, Heddy Soufari, Armel Bezault, Baris Gunduz, Ignacio Fernández, Hugo Vaysset, Matthieu Haudiquet, Anna Kerwien, Rayane Bensaad, Abby Johnson, Miaoxi Liu, Rachel Lavenir, Baptiste Colcombet-Cazenave, Joseph Bondy-Denomy, Jean Cury, Olivier Schwartz, Ariane Briegel, Aude Bernheim

## Abstract

Bacterial immune systems are emerging as models to investigate mechanisms of immunity across domains of life. Here, we directly visualize how a bacterial GTPase-based immune system remodels a viral membrane compartment to halt infection. We demonstrate that the antiphage system Eleos composed of TRAFAC GTPases protects against group 1 jumbo phages by targeting the early phage infection (EPI) vesicle, where early viral transcription takes place. Eleos proteins remodel liposomes *in vitro*, inducing extensive membrane deformation and multilamellar structures. Using *in situ* cryo-electron tomography (cryo-ET), we capture Eleos-mediated structural collapse of the EPI vesicle within infected bacterial cells, associated with the arrest of viral transcription and replication. Extending our investigation from Eleos to other TRAFAC GTPases across domains of life, we identify recurring molecular properties for immunity and show that human GIMAP5 restricts SARS-CoV-2 infection and localizes to late endosomal/lysosomal compartments. Together, these findings establish membrane remodeling as a mechanism of bacterial antiviral immunity and highlight the potential of bacterial systems to reveal molecular activities relevant to immunity across domains of life.

## Introduction

GTPases are central regulators of diverse cellular processes, including translation, signal transduction, membrane trafficking and immune defense (Verstraeten et al. 2011; Kim et al. 2012; Nielsen 2020; Lau et al. 2016). Among them, the TRAFAC (translation factor-related) class comprises a large and evolutionarily diverse group of P-loop GTPases with representatives found across domains of life (Leipe et al. 2002). Several TRAFAC families play important roles in cell-autonomous immunity, including myxovirus resistance proteins (Mx), guanylate-binding proteins (GBPs), immunity-related GTPases (IRGs) and GTPases of immunity-associated proteins (GIMAPs) (Martens and Howard 2006; Kim et al. 2012; Haller et al. 2015). These GTPases provide protection against a broad range of pathogens through distinct molecular mechanisms. For example, GBP2 and GBP5 reduce viral infectivity by interfering with the processing of viral envelope glycoproteins (Braun et al. 2019; Veler et al. 2024).

Several TRAFAC families exhibit molecular properties such as nucleotide-dependent conformational changes, oligomerization and membrane association. These features are particularly well characterized in the dynamin superfamily, whose members assemble into higher-order structures and use GTP hydrolysis to generate mechanical forces on membranes, driving processes such as membrane constriction and fission (Praefcke and McMahon 2004; Ferguson and De Camilli 2012; Daumke and Praefcke 2016). Similar membrane-associated properties are found among immune GTPases. For instance, IRGs and GBPs accumulate on pathogen-containing vacuoles and contribute to their disruption during intracellular bacterial and protozoan infections (Haldar et al. 2015; Martens et al. 2005; Zhao et al. 2009; Meunier et al. 2014). The human dynamin-like GTPase MxA restricts influenza and other RNA viruses by targeting viral nucleocapsids and interfering with their viral life cycle (Haller et al. 2015; McKellar et al. 2025). MxA also exhibits membrane-binding properties and can assemble into oligomeric structures that induce membrane tubulation *in vitro*, although the contribution of these membrane-associated activities to its antiviral function remains unclear (Accola et al. 2002; von der Malsburg et al. 2011). The GIMAP family includes membrane-associated GTPases capable of nucleotide-dependent oligomerization (Schwefel et al. 2010). These observations highlight recurring membrane-associated properties among immune TRAFAC GTPases, although how these properties contribute to their diverse immune functions remains incompletely understood.

Recent discoveries have revealed that several components of eukaryotic immunity, including cGAS–STING and viperins, share evolutionary origins with bacterial antiphage defense systems (Cohen et al. 2019; Bernheim et al. 2020; Morehouse et al. 2020; Whiteley et al. 2019). Studying these systems in bacteria has provided insights into conserved immune mechanisms, highlighting the potential of bacterial antiphage systems as experimentally tractable models for investigating immunity across domains of life. More recently, comparative genomics suggested an evolutionary connection between the bacterial antiphage system Eleos (Millman, et al. 2022) and eukaryotic GIMAPs, leading to the identification of previously unrecognized antiviral activities in human GIMAPs (Cury et al. 2024).

Here, we demonstrate that the bacterial antiphage system Eleos remodels an essential membrane compartment formed during phage infection, preventing viral transcription and replication. We then investigate whether these molecular properties are shared among eukaryotic immune TRAFAC GTPases, including human GIMAPs.

### Eleos acts specifically against jumbo phages

We first sought to identify all Eleos systems present in bacteria to capture their diversity. To do so, we built HMMs profiles for LeoA and LeoBC and searched for homologs across 32,798 bacterial genomes. We identified a total of 606 Eleos systems, comprising 1,382 proteins (**Supplementary Table S1**), which were found in 1.8% of bacterial genomes across a broad taxonomic range, including both Gram-positive and Gram-negative bacteria. LeoA and LeoBC have co-evolved, giving rise to at least three different subtypes (**Figure 1A**). These subtypes differ mainly in the presence of an insert sequence in subtype-II Eleos, that was split into two proteins in subtype-III Eleos, as illustrated by their genomic architectures and AlphaFold 3 structural predictions (**Figure 1B**, **Figure 1C**).

**Figure 1.**
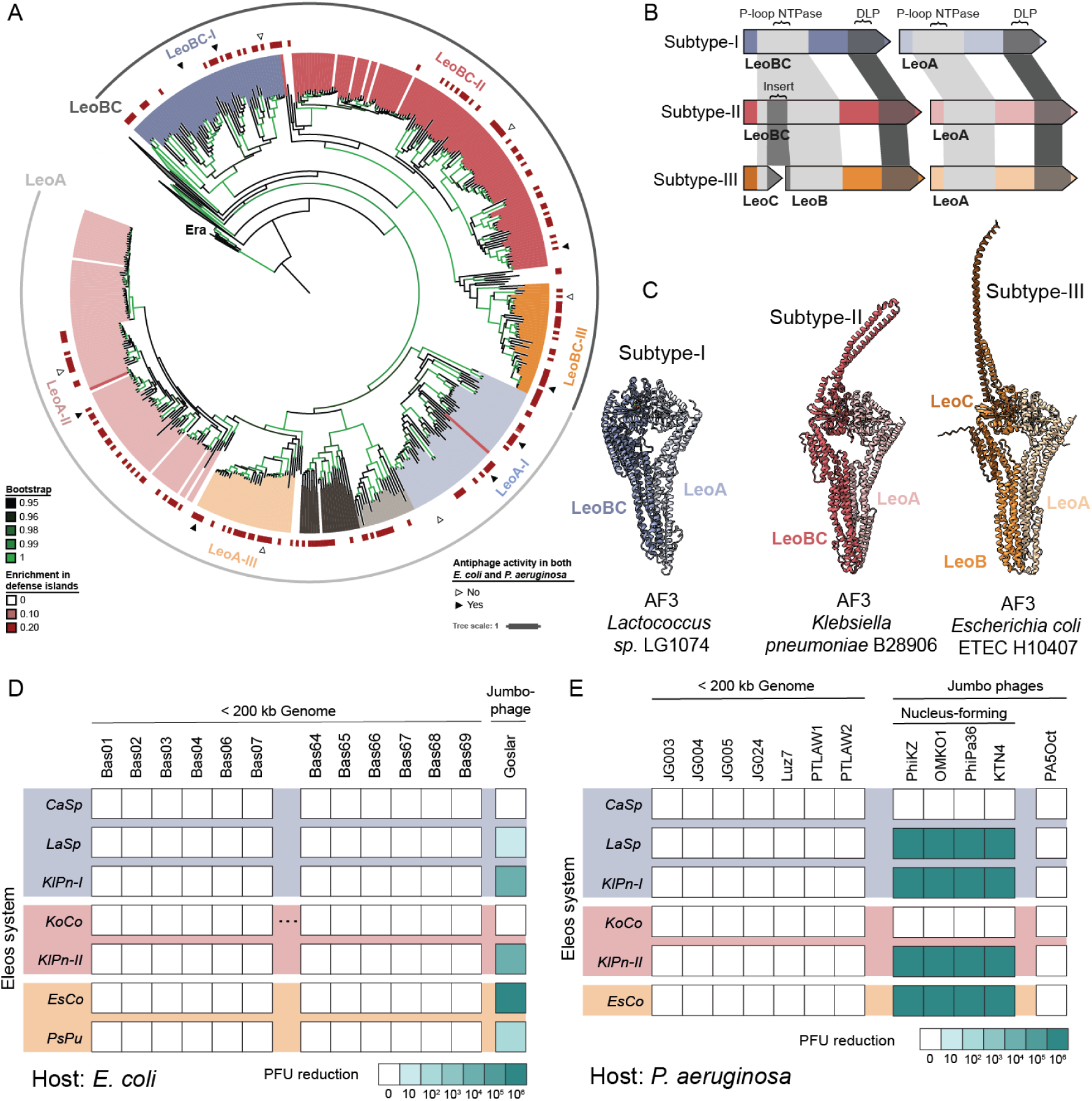
Eleos protects diverse bacteria preferentially against jumbo phages. (**A**) Phylogeny of LeoA and LeoBC proteins based on GTPase domain alignments of representative sequences. Ribosome assembly GTPase Era was used as an outgroup. Inner colors represent the different Eleos subtypes that were detected. The inner ring labels the defense score in shades of red, as the enrichment near defense islands. Tested sequences are represented with arrows, filled for the ones that show anti-phage activity in both *Pseudomonas* and *Escherichia*. (**B**) Representative genomic architecture of different Eleos subtypes that were selected for further experimental validation. NTPase stands for nucleoside-triphosphatase, DLP for dynamin-like protein. (**C**) AlphaFold 3 (AF3) structure prediction of a representative sequence of each Eleos subtype that was selected. Note that the insert in LeoBC is shown as a helical extension in subtype-II. (**D**) Defense profile associated with each selected Eleos sequence when heterologously expressed in *E. coli*. The PFU reduction is calculated when compared to a control plasmid expressing mRFP1. Shadows indicate the subtypes of Eleos each sequence belongs to, blue being subtype-I, red subtype-II and orange subtype-III. (**E**) Defense profile associated with each selected Eleos sequence when heterologously expressed in *P. aeruginosa*. The PFU reduction is calculated when compared to a control plasmid expressing mRFP1. Shadows indicate the subtypes of Eleos each sequence belongs to, blue being subtype-I, red subtype-II and orange subtype-III.

Eleos was previously shown to be active in *Bacillus subtilis* (Millman, et al. 2022). As Eleos is also present in 1.7% of *E. coli* genomes, we hypothesized that its activity would extend to *E. coli* phages. We selected at least two representative sequences from each Eleos subtype for further testing, including those closely related to previously characterized active systems. These sequences were cloned under an inducible promoter (Methods). We then tested the selected candidates against an initial subset of the BASEL collection, that represents a large diversity of *E. coli* infecting phages (Maffei et al. 2021), and found that none of the candidates conferred protection against the phages tested (**Figure 1D, Figure S1A**). In *B. subtilis*, Eleos was found to target jumbo phages, which have large genomes exceeding 200 kilobase pairs. We hypothesized that Eleos might act specifically against jumbo phages and tested the *E. coli* jumbo phage Goslar (Korf et al. 2019). Five out of the seven tested Eleos systems conferred protection against Goslar, although with varying levels of activity (**Figure 1D, Figure S1B**).

To test whether this specificity extends to other bacterial species, we evaluated several *Pseudomonas* phages, including both jumbo and smaller phages, as Eleos is present in 4% of *Pseudomonas aeruginosa* genomes. We recloned most of the candidates tested in *E. coli* into an inducible vector for expression in *Pseudomonas*. We found that most Eleos sequences conferred protection against PhiKZ-related jumbo phages (**Figure 1E, Figure S1C, Figure S1D**), but not against an unrelated jumbo phage, PA5Oct (Drulis-Kawa et al. 2014). Jumbo phages have been classified into three higher-order groups (M. Iyer et al. 2021). All phages inhibited by Eleos in both Gram-positive and Gram-negative bacteria belong to group 1, which includes the nucleus-forming *Chimalliviridae* jumbo phages. Together, these results indicate that Eleos targets group 1 jumbo phages.

### Eleos blocks jumbo phage infection at the EPI vesicle stage

The group 1 jumbo phages that Eleos inhibits in *E. coli* (Goslar) and *P. aeruginosa* (PhiKZ-related phages) all belong to the family *Chimalliviridae*, also known as nucleus-forming jumbo phages (Klusch and Villa 2026; Mozumdar et al. 2025; van Beljouw and Yuping 2026). Their infection cycle involves two successive compartments. Upon infection, the phage genome is enclosed within a host-derived membrane vesicle, termed the early phage infection (EPI) vesicle, where early viral genes are transcribed and their mRNAs exported to the cytosol for translation (Mozumdar et al. 2024; Antonova et al. 2024; Armbruster et al. 2025). A phage-encoded nuclear shell is subsequently formed, enabling genome replication and later gene expression (Chaikeeratisak et al. 2017; Laughlin et al. 2022). As Eleos selectively inhibits nucleus-forming jumbo phages, we hypothesized that it targets a conserved feature of this infection cycle.

To characterize how Eleos blocks infection, we first examined bacterial survival and phage adsorption. Even at a high multiplicity of infection (MOI of 10), Eleos-expressing bacterial populations survived phage infection (**Figure 2A, Figure S2A**). As previously observed for Eleos in *B. subtilis* (Millman, et al. 2022), catalytic mutations in both of the GTPase active sites (Eleos DM) abolished antiviral activity (**Figure 2A**, **Figure S2A**). Eleos did not impair phage adsorption (**Figure S2B**), indicating that it blocks infection after phage attachment.

**Figure 2.**
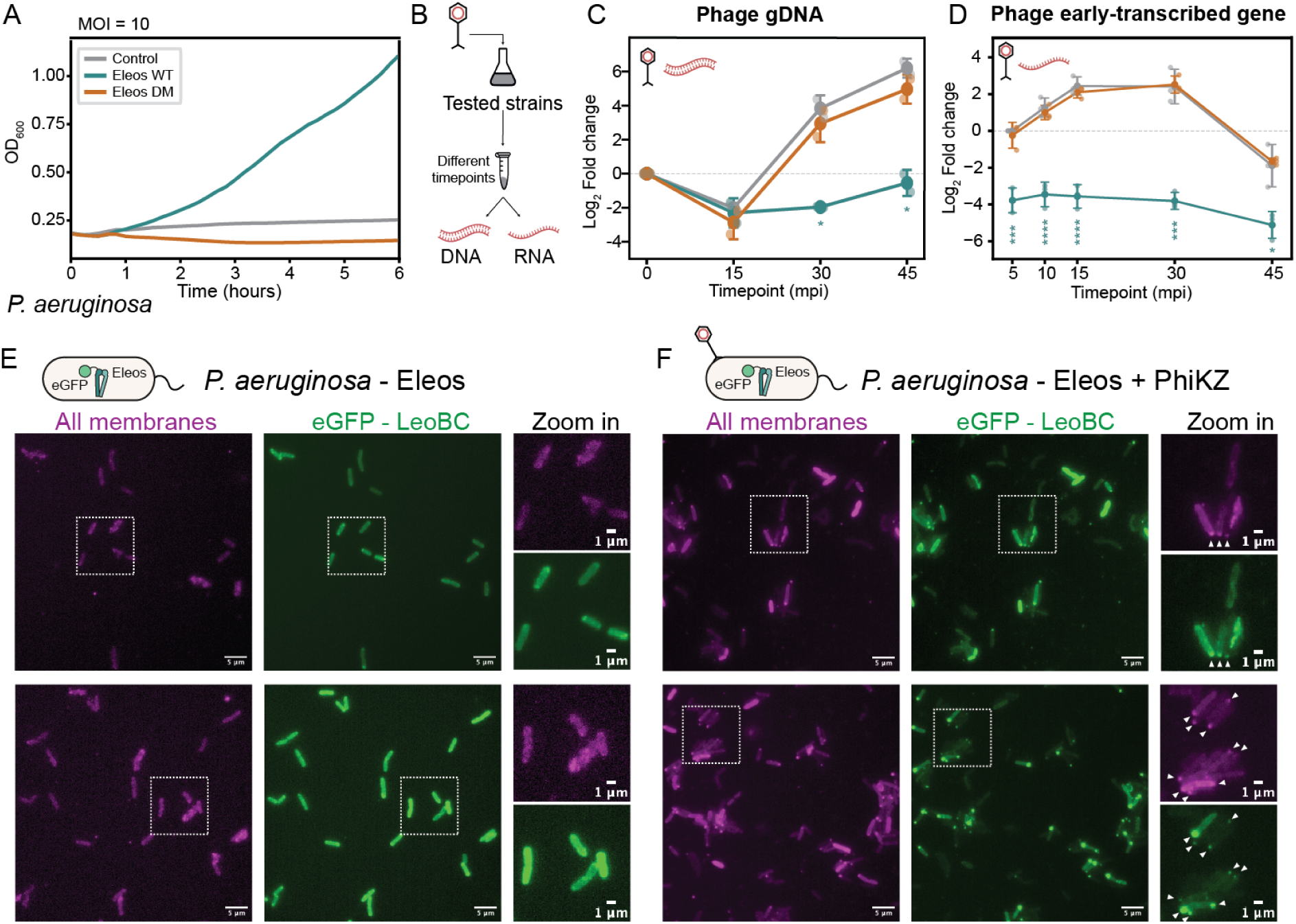
Eleos halts jumbo phage infection at the EPI vesicle level. (**A**) *P. aeruginosa* PAO1 growth curves (OD_600_) transformed with an mRFP1 expressing vector (Control) or a vector containing Eleos WT or a GTPase-dead double catalytic mutant (Eleos DM) infected with PhiKZ phage at an MOI of 10. The graph represents three independent experiments and shows two technical duplicates. (**B**) Schematic representation of the phage nucleic acid quantification experimental set-up to determine the step of the phage infection cycle being targeted by Eleos. (**C**) Phage gDNA levels as measured by qPCR. Two different phage genes were measured and values were normalized to timepoint 0 mpi (minutes post-infection). Two independent experiments are shown. Individual values are shown in light colors while the mean is in dark color (±SD). Statistical significance was assessed using one-way repeated-measures ANOVA at each time point, followed by Dunnett’s multiple-comparisons test against the control. Multiplicity correction was performed within each time point: P < 0.05 (*). (**D**) Phage early transcript levels as measured by RT-qPCR. Three independent experiments are shown. Individual values are shown in light colors while the mean is in dark color (±SD). Statistical significance was assessed on ΔCq values using a one-way repeated-measures ANOVA followed by Dunnett’s multiple-comparisons test for each gene and time point. Eleos WT and Eleos DM were individually compared with the control condition. P-values are indicated as follows: P < 0.05 (*), P < 0.01 (**), P < 0.001 (***), and P < 0.0001 (****). (**E, F**) Fluorescence microscopy images showing all the membranes (MT-DR, in pink) or eGFP-tagged LeoBC (green) in uninfected PAO1 cells (**E**) or infected with PhiKZ at an MOI of 3 (**F**) at 15 minutes post-infection (mpi). Zoom in regions are indicated by a dashed white box. White arrows indicate the foci of EPI vesicles and Eleos at the poles of the cells. Scale bars are 5 µm for the zoom out images and 1 µm for the zoom in.

We next sought to determine which post-adsorption step of the infection cycle was affected (**Figure 2B**). We first quantified phage genome copy number by qPCR targeting two phage loci and found that Eleos prevents phage DNA replication (**Figure 2C**). Consistently, fluorescence microscopy revealed that Eleos-expressing cells failed to form the phage nucleus, which was readily observed in control cells at the same time point (**Figure S2C**). These results indicate that Eleos acts before phage nucleus formation.

Nucleus-forming jumbo phages encode a virion-packaged RNA polymerase that is injected and initiates early transcription within the EPI vesicle (Armbruster et al. 2025; Antonova et al. 2024; Mozumdar et al. 2024). We therefore investigated whether Eleos interferes with this earlier stage of infection, by measuring transcription levels of genes expressed at different timepoints (Yuping et al. 2025). RT-qPCR analysis of early, *kz054*, (**Figure 2D**), middle, *kz180*, and late, *kz153*, PhiKZ genes (**Figure S2D**) revealed that Eleos significantly reduces phage transcription. This transcriptional block depends on Eleos GTPase activity, as a double catalytic mutant (Eleos DM) restored transcript levels to those observed in control cells. We next investigated whether Eleos prevents the formation of the EPI vesicle itself. Using fluorescence microscopy, we observed EPI vesicles as polar puncta, both with membrane and DNA staining, in Eleos-expressing cells, similar to those observed in control cells (**Figure S2E**), consistent with previous observations for this phage (Mozumdar et al. 2024). Together, these results indicate that Eleos acts after EPI vesicle formation, but before early phage transcription.

Given the relationship between Eleos and dynamin-like GTPases involved in membrane remodeling, we hypothesized that Eleos might act directly on the EPI vesicle, as described for the antiphage system JukAB (Yuping et al. 2025). To investigate this possibility, we fused eGFP to the N-terminus of LeoBC from the KlPn-I Eleos system and confirmed that the fusion retained antiphage activity against PhiKZ (**Figure S2F**). In uninfected cells, LeoBC was broadly distributed, with slight enrichment at the cell poles (**Figure 2E**). Upon PhiKZ infection, LeoBC accumulated in polar foci that colocalized with the EPI vesicle membrane marker (**Figure 2F**). These findings suggest that Eleos acts on the EPI vesicle, preventing subsequent phage nucleus formation and genome replication.

### Eleos causes a structural collapse of the EPI vesicle by membrane remodeling

Classical dynamins self-assemble into rings and helices on membranes, inducing membrane tubulation and driving constriction and fission (Praefcke and McMahon 2004; Sweitzer and Hinshaw 1998; Hinshaw and Schmid 1995). Given that Eleos and dynamins both belong to the TRAFAC class of GTPases, we hypothesized that Eleos might also remodel membranes to disrupt the EPI vesicle and halt phage infection. To this aim, we purified LeoA and LeoBC from *E. coli* and *Klebsiella pneumoniae* and incubated them with liposomes mimicking the lipid composition of the *E. coli* inner membrane (Zerrouk et al. 2008). We then examined the liposomes by cryo-electron microscopy. In the absence of proteins, liposomes were predominantly unilamellar, with relatively uniform diameters (**Figure 3A, Figure S3A**). Incubation with Eleos for 60 minutes induced striking morphological changes, with liposomes becoming polyfaceted and multilamellar (**Figure 3B, Figure S3B**). Notably, unlike classical dynamins, Eleos did not form detectable extended protein coats or helical assemblies on the liposomes, suggesting a distinct mode of membrane remodeling. These results suggest that Eleos can remodel lipid membranes *in vitro* without additional protein partners or viral proteins acting as triggers.

**Figure 3.**
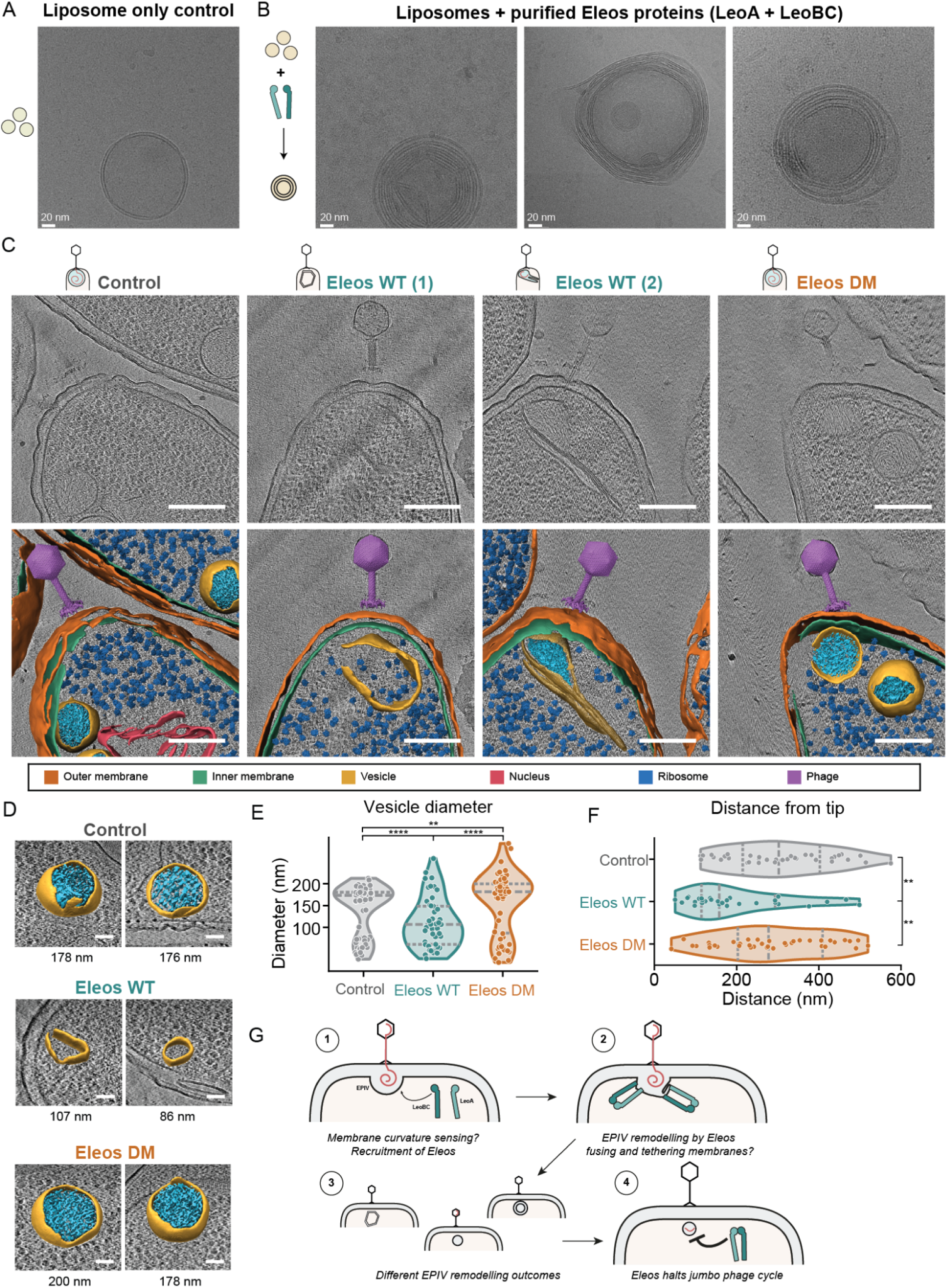
**Eleos causes a structural collapse of the EPI vesicle to halt phage infection**. (**A**) Representative cryo-EM micrographs of a liposome from the control condition. (**B**) Representative cryo-EM micrographs of three multilamellar and polyfaceted liposomes after incubation for 60 minutes with purified Eleos proteins. (**C**) (Top) Tomographic slices (5-slice average, 10 Å/pixel) through a control cell (empty vector), two Eleos-expressing cells (Eleos WT) and one double-mutant catalytic dead Eleos-expressing cell (Eleos DM), each with a phage infecting at the pole. (Bottom) The same views with the segmentation rendered in 3D (color key below): outer membrane, inner membrane, vesicles and, in the control cell, nucleus, segmented by hand. Ribosomes (blue) are a low-pass-filtered ribosome map placed at random positions and orientations in the segmented cytoplasm, at a fixed spacing, for illustration only. The phage (purple) is low-pass-filtered capsid and tail maps fitted by hand to the phage visible in the tomogram. Scale bar, 200 nm. (**D**) Intracellular vesicles from Control, Eleos WT and Eleos DM cells: tomographic slice through the centre of each vesicle with its segmented membrane rendered in 3D (gold), viewed at 35° from the slice normal so that the membrane above the slice is seen in perspective. All vesicles at the same scale, their diameter is shown under their image. Scale bars, 50 nm. (**E**) Quantification of the vesicle diameter across tomograms of Control, Eleos WT or Eleos DM conditions. Each dot represents an individual vesicle. Dashed lines indicate the median and interquartile range. Statistical significance of the difference in distributions was assessed using cluster-aware permutation Kolmogorov–Smirnov tests: P < 0.01(**), P < 0.0001 (****). (**F**) Quantification of the distance of the vesicles from the tip of the cell across tomograms of Control, Eleos WT or Eleos DM conditions. Each dot represents an individual vesicle. Dashed lines indicate the median and interquartile range. Statistical significance was assessed using cluster-aware permutation Kolmogorov–Smirnov tests: P < 0.01 (**). (**G**) Schematic representation of the proposed mechanism of action of Eleos. Eleos might sense the inward curvature of the membrane upon phage infection. After pinching the membrane, Eleos might remodel it by fusion and tethering mechanisms, leading to different EPI vesicle remodeling outcomes that all lead to the halt of the phage infection.

To determine whether similar membrane alterations occur during phage infection, we performed *in situ* cryo-electron tomography (cryo-ET) of *P. aeruginosa* cells expressing Eleos WT or a double-catalytic mutant (DM) or carrying an empty-vector (Control), all infected with PhiKZ and plunge-frozen at 15 minutes post-infection (mpi). In control cells, we observed multiple EPI vesicles per infected cell, likely reflecting the high MOI of 3, together with newly formed phage nuclei (**Figure 3C**, left, **Figure S3C**, left and **Figure S3D**). These tomograms resemble tomograms obtained from several *Chimalliviridae*, including PhiKZ, Goslar and 201phi2-1, at similar timepoints (Antonova et al. 2024; Laughlin et al. 2022; Armbruster et al. 2025). By contrast, Eleos expression produced a spectrum of EPI vesicle collapse phenotypes. These mirrored our liposome assays, including faceted and multilaminar vesicles, and also included onion ring-like concentric vesicles (**Figure S3C** and **Figure S3D**). Two striking examples are shown in **Figure 3C**. In the middle left panel, Eleos WT (1), the vesicle appears double-lamellar and faceted, with loss of integrity evidenced by cytosolic contents, including ribosomes, observed within it. In the middle right panel, Eleos WT (2), the vesicle is extensively refolded into a crepe-like, pleated structure with compromised integrity but still some phage DNA within it.

Segmentation of vesicles from infected *P. aeruginosa* cells expressing Eleos WT or Eleos DM, or carrying an empty-vector control, revealed several differences. The distribution of the diameter of vesicles differs across experimental conditions (**Figure 3D** and **Figure 3E**). Control vesicles are predominantly distributed around 150-200 nm, with an additional population of smaller vesicles that are generally close to the nucleus. Eleos vesicles showed a greater concentration of smaller diameters, particularly around 50-110 nm, although larger vesicles are also observed, like the ones shown in **Figure 3C**. Eleos DM vesicles have a distribution that resembles that of control vesicles, but some instances of vesicles being remodeled in a similar manner to Eleos WT are observed (**Figure S3C**). This is consistent with other proteins of the same superfamily being capable of some membrane remodeling when the GTPase activity is compromised (Francy et al. 2015; Sundborger et al. 2014; Stepanyants et al. 2015). We also observed less DNA content in vesicles formed in Eleos WT expressing cells when compared to control vesicles (**Figure S3E**). After formation, EPI vesicles have been reported to migrate from the cell pole towards midcell in association with the developing phage nucleus (Antonova et al. 2024). We measured this in our tomograms as the distance from the tip of the cell to where vesicles are located in the cytoplasm (see Methods) and observed that in control and Eleos DM cells this distance is larger than in Eleos WT cells, where vesicles are closer to the cell tip (**Figure 3F**). We conclude that Eleos causes a structural collapse of the EPI vesicle through extensive membrane remodeling, preventing progression of the phage replication cycle (**Figure 3G**).

### Immune TRAFAC GTPases share molecular properties across domains of life

Having established membrane remodeling as a mechanism of Eleos-mediated antiviral defense, we next investigated whether the molecular properties associated with this activity are shared more broadly among TRAFAC GTPases, including those involved in eukaryotic immunity. We reconstructed the evolutionary relationships of 19 TRAFAC families comprising 950 proteins using a partitioned alignment combining sequence and structural information (**Figure 4A**). Although several deep relationships remain unresolved, our analysis recovered major evolutionary groupings previously proposed for these GTPases (Leipe et al. 2002; Schwefel et al. 2010). Eleos belongs to a clade of dynamin-related GTPases, which also includes eukaryotic antiviral GTPases such as Mx and IRGs. GIMAPs group with plant Toc GTPases within a distinct clade comprising septins, GBPs and atlastins. Together, these two clades form a predominantly eukaryotic assemblage of GTPases associated with membrane dynamics and immunity, within which Eleos and bacterial dynamin-like proteins represent the only bacterial families sampled (**Figure 4B, Supplementary Table 2**).

**Figure 4.**
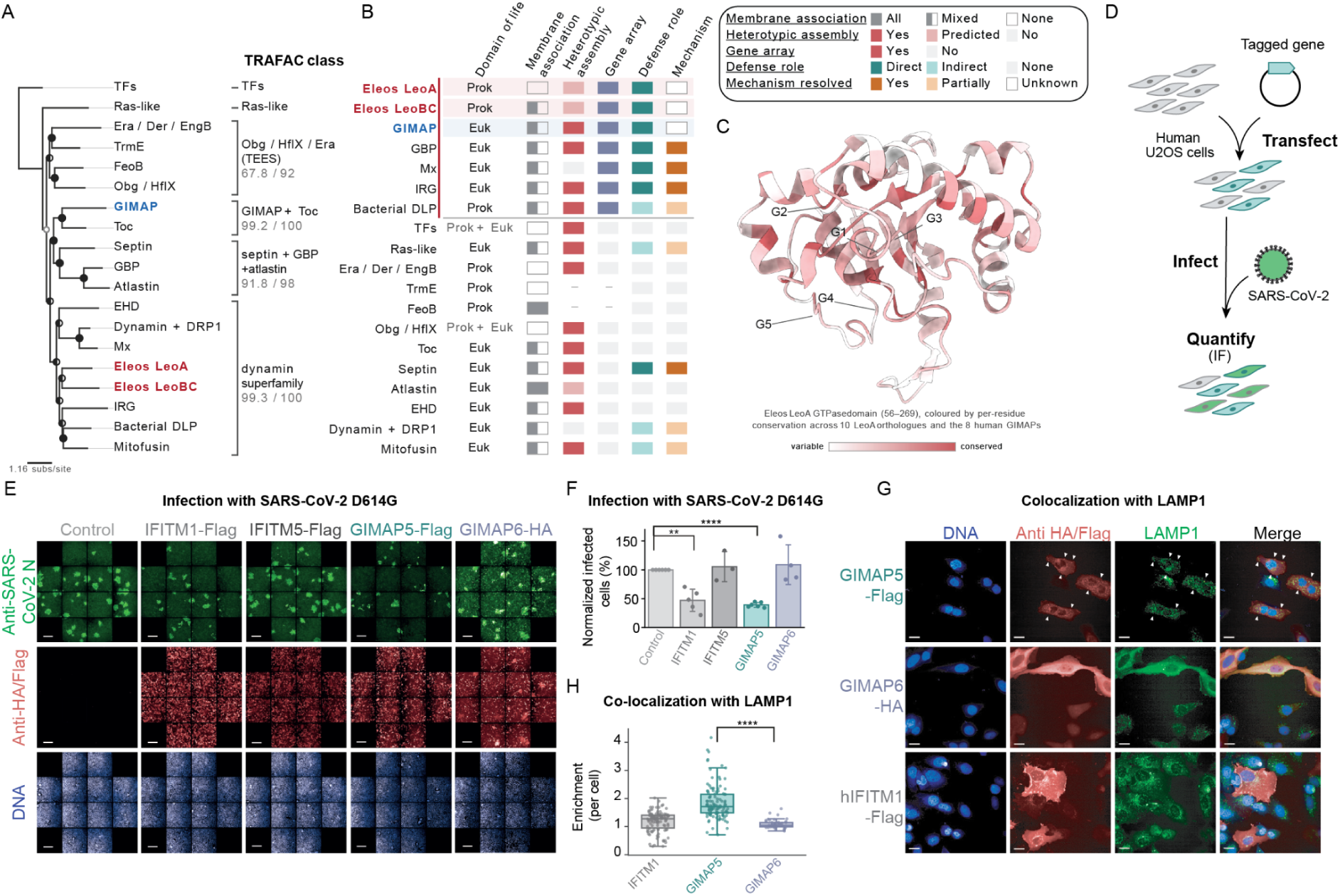
Immune TRAFAC GTPases share molecular properties across domains of life. **(A)** Maximum-likelihood phylogeny of 19 TRAFAC GTPase families (950 proteins), inferred from a partitioned alignment of amino acid sequences and 3Di structural states, constraining individual families to monophyly and rooted on translation factors. Filled circles indicate branches with UFBoot ≥ 90 and recovered in ≥ 50 of 100 trees inferred from resampled protein sets; half-filled circles indicate branches meeting only one criterion; open circles indicate branches meeting neither. Brackets indicate higher-level groupings recovered in the phylogeny, with SH-aLRT/UFBoot support values indicated in grey. **(B)** Comparison of molecular and functional properties across the same 19 TRAFAC families. Eleos LeoA, Eleos LeoBC and GIMAPs are highlighted, and families organized in tandem gene arrays are grouped above the horizontal line. Membrane association was assessed by the presence of a predicted hydrophobic segment C-terminal to the G domain across sequence clusters within each family. Property encodings are defined in the key, and supporting evidence is provided in **Supplementary Table 2**. References: (Cury et al. 2024; Michie et al. 2014; Zhao et al. 2009; Haller et al. 2015; Guo et al. 2022; Leipe et al. 2002; Lau et al. 2016; Verstraeten et al. 2011; Sheikh et al. 2023; Pan et al. 2007; Limoges et al. 2021; Nantais et al. 1996; Accola et al. 2002; Martens et al. 2004; Low and Löwe 2006; Low et al. 2009; Buss et al. 1991; Dudler and Gelb 1996; Marlovits et al. 2002; Qbadou et al. 2003; Hiltbrunner et al. 2001; J. Zhang et al. 1999; Cannon et al. 2019; P.-P. Zhu et al. 2003; Shah et al. 2014; Bustillo-Zabalbeitia et al. 2014; Vallis et al. 1999; Mattie et al. 2017; Schwefel et al. 2013, 2010; Ghosh et al. 2006; Kuhm et al. 2025; S. Zhu et al. 2024; Gao et al. 2010; Rennie et al. 2014; Saijo-Hamano et al. 2022; Ghosh et al. 2004; J. Liu et al. 2018; Wang et al. 2019; Kjeldgaard et al. 1993; Pai et al. 1990; Tu et al. 2009; Ruzheinikov et al. 2004; Robinson et al. 2002; Buglino et al. 2002; Dey et al. 2018; Penneru et al. 2026; Sun et al. 2002; Sirajuddin et al. 2007; Byrnes et al. 2013; Byrnes and Sondermann 2011; Bian et al. 2011; Daumke et al. 2007; Kong et al. 2018; Chappie et al. 2010; Cao et al. 2017; Li et al. 2019; Yan et al. 2018; Millman, et al. 2022; Kutsch et al. 2020; Verhelst et al. 2012; Patzina et al. 2014; Gao et al. 2011; Martens et al. 2005; Okuma et al. 2024; Shafqat et al. 2026; Spanò and Galán 2012; Spanò et al. 2016; M. Chen et al. 2020; Xian et al. 2024; Krokowski et al. 2018; Lobato-Márquez et al. 2021; S. Chen et al. 2020; Gold et al. 1999; Yasukawa et al. 2009) **(C)** Alphafold model of the Eleos LeoA (WP_000787447.1) GTPase domain (residues 56–269), colored by per-residue sequence conservation across ten LeoA orthologs and eight human GIMAP-family proteins. The five canonical GTPase motifs (G1–G5) are indicated. (**D**) Outline of the experimental set-up to study the antiviral role of GIMAPs. (**E**) Immunofluorescence images of GIMAPs or IFITM1 (in red) and SARS-CoV-2 (in green). Nuclei (DNA) are stained with Hoechst 33342 (blue). Scale bar 500 µm. (**F**) Quantification of the antiviral activity of GIMAPs against SARS-CoV-2. Bars represent the mean of three independent experiments; dots represent biological replicates (±SD). Statistical significance was assessed using unpaired t-test with Welch’s correction: P < 0.0001 (****) and P < 0.01 (**). (**G**) Immunofluorescence images of GIMAPs co-localization with endosomal markers. Nuclei (DNA) are stained with Hoechst 33342 (blue), GIMAPs are shown in red and LAMP1 signal in green. Punctuated GIMAP5 and its co-localization with LAMP1 are pointed to with white arrows. Scale bar 20 µm. (**H**) Quantification of the localization of GIMAPs with LAMP1 signal. Boxplots show the median and interquartile range (25th–75th percentiles), with whiskers extending to 1.5 times the interquartile range of three independent experiments; dots represent individual cells. Statistical significance was assessed using unpaired t-test with Welch’s correction: P < 0.0001 (****).

We next compared the molecular properties of these 19 TRAFAC families, focusing on molecular features of Eleos: membrane association, heterotypic assembly, tandem gene organization and involvement in immunity (**Figure 4B, Supplementary Table 2**). Membrane association and heterotypic assembly were widespread, despite substantial diversity in their molecular determinants. Notably, tandem gene organization was associated with immunity: six of the seven families organized in gene arrays (Eleos LeoA, Eleos LeoBC, GBP, Mx, IRG and bacterial DLPs) have established direct or indirect defense functions (McKellar et al. 2025; Zhao et al. 2009; Martens et al. 2005; Meunier et al. 2014; Guo et al. 2022), the seventh being GIMAPs (Cury et al. 2024). Thus, the combination of membrane association, interactions between related GTPases and tandem gene organization that characterizes Eleos is recurrent among evolutionarily diverse immune TRAFAC GTPases.

Among these families, GIMAPs stood out because they share these three properties with Eleos, yet the molecular mechanisms underlying their immune functions remain largely unknown. Despite extensive sequence divergence (14% identity between the LeoA and GIMAP5 G domains), Eleos and GIMAPs retain a conserved GTPase core (**Figure 4C**). Their membrane-association architectures nevertheless differ, with an internal hydrophobic segment in LeoBC and a C-terminal anchor in membrane-anchored GIMAPs. We previously identified antiviral activity for human GIMAP5 and GIMAP6 against herpes simplex virus 1 (HSV-1), with GIMAP6 displaying stronger restriction (Cury et al. 2024). Given their shared molecular properties with Eleos, we wondered whether GIMAP-mediated antiviral activity could similarly involve targeting pathogen-associated membrane compartments. In eukaryotic cells, endosomes represent a candidate compartment, as many viruses exploit the endosomal pathway to enter cells.

We transiently expressed GIMAP5 or GIMAP6 in human U2OS-ACE2 cells (**Figure 4D**). SARS-CoV-2 enters into target cells by either fusion at the plasma membrane or after endosomal capture (Koch et al. 2021; Hoffmann et al. 2020). This second pathway is thought to be predominant in U2OS-ACE2 cells that lack the surface protease TMPRSS2 (Koch et al. 2021). The presence of ACE2 and GIMAP proteins was verified by flow cytometry (**Figure S4A**); cells were then infected with two SARS-CoV-2 strains (the ancestral D614G virus and the JN.1 Omicron variant). The percentage of infected cells was determined by quantifying positive cells by immunofluorescence and flow cytometry at 24 hours post infection (**Figure 4D, Figure S4A**). Overexpression of GIMAP5 reduced D614G infection to the same extent as the known antiviral restriction factor IFITM1 (**Figure 4E**, **Figure 4F**) (Prelli Bozzo et al. 2021). In contrast, GIMAP6 had no significant effect against D614G. We used as a control IFITM5, a protein with no antiviral activity (Ren et al. 2020; Friedlová et al. 2022), which did not decrease D614G infection (**Figure 4E**, **Figure 4F**). Similar results were obtained with JN.1, which was restricted by GIMAP5 and not by GIMAP6 (**Figure S4B**, **Figure S4C**). We next examined the subcellular localization of GIMAP5 and GIMAP6. GIMAP5 displayed a punctate distribution and colocalized with the late endosomal/lysosomal marker LAMP1 (**Figure 4G** and **Figure 4H**) but not with the early endosomal marker EEA1 (**Figure S4D** and **Figure S4E**). In contrast, GIMAP6 exhibited a more diffuse cytoplasmic distribution, without detectable colocalization with these markers (**Figure 4G**, **Figure 4H**, **Figure S4D** and **Figure S4E**). Our observation that GIMAP5 accumulates in the endosomal compartment suggests that its antiviral activity may involve an endosomal stage of infection.

## Discussion

Our study illustrates how bacterial immune systems can serve as models to investigate the molecular functions of immune GTPases across domains of life. By characterizing the bacterial antiphage system Eleos, we uncover a membrane-remodeling mechanism of antiviral defense in which Eleos disrupts the early phage infection (EPI) vesicle, preventing viral transcription and replication. Our comparative analysis of TRAFAC GTPases reveals recurring molecular properties across diverse families, while our investigation of human GIMAP5 identifies an antiviral activity associated with endosomal localization. Together, these findings highlight the importance of membrane-associated activities in immunity.

Our findings suggest that Eleos recognizes specific properties of the EPI vesicle membrane to trigger its remodeling. Indeed, purified Eleos proteins induce extensive deformation and multilamellar structures in liposomes in the absence of viral components, suggesting that membrane properties such as lipid composition or curvature may be sufficient to trigger Eleos activity. In particular, Eleos could recognize the unusual inward curvature of either forming or already formed EPI vesicles, potentially resembling the curvature-dependent activities of dynamin-related proteins (**Figure 3G**). This may explain how Eleos selectively targets viral vesicles without disrupting the bacterial inner membrane. Whether Eleos acts through membrane tethering, fusion or other remodeling processes remains to be established.

The targeting of EPI vesicles reveals a vulnerability of nucleus-forming jumbo phages. These phages organize their replication within successive compartments that protect viral nucleic acids from bacterial defenses. However, these structures can themselves become targets of immunity. Other antiphage systems, including jumbo phage killer (juk), AVAST type 5 (Avs5), Dionysus and Ophion, have also been implicated in targeting early infection compartments, although through distinct mechanisms (van den Berg et al. 2026; Yuping et al. 2025; Muralidharan et al. 2026). Thus, targeting the EPI vesicle represents a recurring strategy against nucleus-forming phages. More broadly, structures evolved by viruses to evade immunity may simultaneously create new vulnerabilities exploitable by host defenses.

Our study also highlights the importance of *in situ* structural approaches for understanding bacterial immunity. While genetic and biochemical approaches have been essential for characterizing antiphage defense mechanisms, cryo-ET allowed us to directly visualize the structural consequences of Eleos activity within infected cells. As illustrated by studies of eukaryotic innate immune complexes such as NLRP3–ASC (Y. Liu et al. 2023) and, more recently, of phage counter-defense strategies (Morgan et al. 2026), combining *in situ* structural imaging with genetic and biochemical approaches offers a powerful framework for investigating the molecular mechanisms underlying bacterial immunity and its evasion by phages.

Beyond Eleos, our findings raise the question of why GTPases have been repeatedly recruited for immunity. Across distinct TRAFAC families, our comparative analysis highlights recurring properties such as membrane association, oligomerization and gene duplication, which may provide a versatile molecular toolkit for immune defense. Rather than reflecting conservation of a single antiviral mechanism, these shared properties may enable diverse GTPases to interfere with pathogen-associated cellular structures.

Although the infection cycle of nucleus-forming jumbo phages is highly specialized, its reliance on membrane-bound compartments raises parallels with the endosomal pathways exploited by many eukaryotic viruses. In line with this hypothesis, we show that human GIMAP5 restricts SARS-CoV-2 infection and localizes to late endosomal/lysosomal compartments, suggesting that its antiviral activity may involve an endosomal stage of infection. Although a conserved mechanism between Eleos and GIMAPs remains to be established, our work highlights the potential of bacterial immune systems as experimentally tractable models to investigate immune mechanisms across domains of life.

## Materials and Methods

### Bioinformatic detection of Eleos and phylogeny

*Homology detection:* Eleos systems were detected in 32,798 complete bacterial genomes from RefSeq (May 2023 release) using DefenseFinder (v2.0.2) (Tesson et al. 2024). This yielded 606 Eleos systems comprising 1,382 proteins (**Supplementary Table 1**).

*Clustering and alignment:* LeoA and LeoBC proteins were clustered with MMseqs2 (version 18-8cc5c) (Steinegger and Söding 2017) at 95% amino acid sequence identity and 95% mutual coverage (--cov-mode 0), giving 706 representative proteins. Representatives were aligned with MUSCLE v5.1 using -super5 (Madeira et al. 2024). To root the tree, 10 Era GTPase proteins were added to the alignment with MAFFT --add (v7.525) (Katoh et al. 2019), giving 716 sequences. The alignment was trimmed with ClipKIT (v2.12.1) in gappy mode, removing columns with more than 95% gaps (Steenwyk et al. 2020).

*Phylogenetic inference:* A maximum-likelihood tree was inferred with IQTree (v2.4.0) (Minh et al. 2020), with automatic model selection using ModelFinder (-m TEST) (Kalyaanamoorthy et al. 2017). The best-fit model was chosen according to Bayesian Information Criterion (BIC) and corresponds to Q.pfam+F+I+G4. Branch support was assessed with 1,000 ultrafast bootstrap replicates. The set of 10 Era proteins was used as an outgroup to root the tree. Trees were visualized and annotated in iTOL (Letunic and Bork 2024). Eleos subtypes were defined manually based on the tree topology.

*Structure prediction:* Structure prediction of selected candidates bound to GTP and magnesium ions (one per protein) for each Eleos subtype was performed using Alpha Fold 3 through the AlphaFold server (Abramson et al. 2024). LaSp-I structure ipTM is 0.79 and pTM 0.8, KlPn-II structure ipTM is 0.74 and pTM 0.74 and EsCo-III structure ipTM is 0.76 and pTM 0.76.

### Strains, phages and plasmids

Bacterial plasmids, phages and strains used in this study are listed in the **Supplementary Table 3**. All strains were grown in Luria-Bertani (LB) media at 37°C (and shaking at 180 rpm for liquid cultures). Antibiotics were added for selection of strains transformed with plasmids, carbenicillin (100 µg/mL) for *E. coli* and gentamicin (50µg/mL) for *P. aeruginosa*. Inducer was added as specified for each experiment.

### Cloning and bacterial transformation

All the selected Eleos candidates were synthesized and cloned by GenScript into the pBbA8a plasmid for *E. coli* expression. For cloning in *P. aeruginosa*, Eleos candidates were amplified by PCR and incorporated into the pHERD30T plasmid using the NEBuilder^®^ HiFi DNA Assembly Master Mix (NEB) using manufacturer’s instructions. Plasmids were transformed first in NEB^®^ 5-alpha Competent *E. coli* cells (NEB) for amplification and were purified using the PureYield™ Plasmid Miniprep System kit (Promega). All plasmids’ sequences were verified by whole plasmid sequencing by Plasmidsaurus. A motile derivative of *E. coli* K-12 MG1655, with an insertion sequence upstream of the flagellar regulator *flhD* (IS-*fhlD*) was transformed with 10 ng of the pBbA8a-Eleos plasmids by heat-shock. This strain can be infected by Goslar while the WT *E. coli* K-12 MG1655 cannot. Electroporation was used to transform *P. aeruginosa* PAO1. Briefly, cells were grown to an OD_600_ of 0.4, pelleted by centrifugation at 4,000 g for 10 minutes and washed two-times in 300 mM sucrose to a final concentration of 10^11^ cells/mL. Electroporation of 2 µg of plasmid was performed using a MicroPulser Electroporator (BioRad) with the Ec1 setting using prechilled cuvettes. Transformants were selected using the corresponding antibiotic.

### Phage amplification

Phages from the Basel collection (Maffei et al. 2021) were amplified using *E. coli* K-12 MG1655 as the amplification strain. Overnight cultures were diluted 1/100 in 10 mL of LB media and grown at 37°C with shaking (180 rpm) until an OD_600_ of 0.2 before adding phages (10 µl of phages at 10^8^-10^10^ PFU/mL titers) and supplementing with 5 mM MgSO_4_ and 5 mM CaCl_2_. Bacterial and phage mixtures were further incubated until clear lysis was observed. Phages were recovered from the supernatant after centrifugation for 10 minutes at 4,000 g. The cleared lysate was then filtered through 0.22 µm filters, and a few drops of chloroform were added. Phages were stored at 4°C for short-term use.

Goslar phage was amplified using *E. coli* K-12 MG1655 (IS-*fhlD*) as the amplification strain. Overnight cultures were diluted 1/100 in 50 mL of LB media and grown at 37°C with shaking (180 rpm) until an OD_600_ of 0.2 before adding phages (1 µl of phages at 10^4^-10^5^ PFU/mL titers) and supplementing with 10 mM MgSO_4_ and 5 mM CaCl_2_. Bacterial and phage mixtures were further incubated overnight. A few drops of chloroform were added to the lysates, and phages were recovered from the supernatant after centrifugation for 10 minutes at 21,000 g. The cleared lysate was then filtered through 0.45 µm filters, and a few drops of chloroform were added. Higher titers were obtained after concentrating using 100 kDa Amicon filters. Phages were stored at 4°C for short-term use and re-amplified regularly due to an observed loss of phage titers over time.

*Pseudomonas* infecting phages were amplified using *P. aeruginosa* PAO1 as the amplification strain. Phages were obtained using the same protocol as for the Basel collection with a few modifications for the jumbo phages, that were filtered through 0.45 µm filters. Phages were stored at 4°C for short-term use.

### Phage plaque assays

For regular sized phage plaque assays, a single layer of LB soft agar (0.7% w/v) with 5 mM MgSO_4_ and 5 mM CaCl_2_ was mixed with either 200 µl of overnight cultures of the corresponding strains for 20 mL round plates or 400 µl for 40 mL square plates. For induction of Eleos systems, 0.2% arabinose was added for the *E. coli* cultures and no arabinose for the *P. aeruginosa* ones, as the leaky expression was sufficient to see the defense phenotype. For jumbo phage plaque assays, the double layer method was used: a first layer of LB-agar (1.5% w/v) was poured on plates and let to air-dry under a microbiological hood before pouring a layer of soft agar (0.3% w/v) with 5 mM MgSO_4_ and 5 mM CaCl_2_ mixed with either 200 µL of overnight cultures of the corresponding strains for 20 mL round plates or 400 µl for 40 mL square plates. The induction and growing conditions were the same as for regular sized phages.

After adding the soft agar with the bacteria, plates were left to dry under the hood and express the different Eleos sequences for 30 minutes before spotting 1-2µL of 10-fold serial dilutions of the corresponding phages. After drying under the hood for further 15 minutes, plates were incubated 16 hours at 37°C before imaging and plaque counting.

### Adsorption assay

Adsorption assays were done on *P. aeruginosa* PAO1 strains expressing either EsCo-III Eleos or mRFP1 as a control. Overnight cultures were diluted 1/100 in 10 mL of LB and grown until 0.2 OD_600_ before adding PhiKZ phage at an MOI of 0.01. Supernatant aliquots of 50 µL were collected at different time points of 0, 2, 4, 6, 8 and 10 minutes post-infection (mpi) and immediately put on ice on prechilled tubes containing a few drops of chloroform. After centrifugation at 4,000 g for 10 minutes, supernatants were diluted 10-fold and spotted on *P. aeruginosa* PAO1 lawns prepared as explained in the “Phage plaque assays” section.

### Growth curves

Liquid infection assays were performed in 96-well plates in a Tecan Infinite plate reader, with readings taken every 10 min for 6 h. Briefly, overnight PAO1 cultures transformed with either mRFP1 (Control), EsCo-III-Eleos (Eleos WT) or a double catalytic mutant of Eleos (Eleos DM) were diluted 1/100 and grown until 0.2 OD_600_ before adding 5 mM MgSO_4_ and 5 mM CaCl_2_ and 0.02% arabinose and incubated for further 30 minutes at 37°C shaking. Then, 180 µL of bacterial cells were added to the 96-well plate where 20 µL of phage had been already added to have the corresponding final MOI. Orbital shaking was added to the measurement program to ensure aeration throughout the experiment.

### Phage nucleic acids measurement (qPCR and RT-qPCR)

Phage genomic DNA and RNA levels were measured after extracting them by qPCR and RT-qPCR. Briefly, overnight PAO1 cultures transformed with either mRFP1 (Control), EsCo-III-Eleos (Eleos WT) or a double catalytic mutant of Eleos (Eleos DM) were diluted 1/100 and grown until 0.6 OD_600_ before adding 5 mM MgSO_4_ and 5 mM CaCl_2_ and PhiKZ phage to an MOI of 2. At time points 0, 5, 10, 15, 30 and 45 mpi two-times 1 mL of the mixture were collected and immediately put on ice. Cells were spun at 6000 g for 5 minutes and the supernatant was removed. Total DNA was extracted from one of the tubes using the Quick-DNA Miniprep Plus Kit (Zymo Research), while total RNA was extracted from the other tube using the Monarch total RNA Miniprep kit (NEB). Both DNA and RNA were quantified before using. DNA was stored at -20°C, while RNA was stored at -80°C. For the qPCR, the Luna® Universal qPCR Master Mix (NEB) was used with 10 ng of DNA per reaction, while the RT-qPCR was performed in single-step reaction using the Luna® Universal One-Step RT-qPCR Kit (NEB) with 10 ng of RNA. The probes used are listed in **Supplementary Table 4** and are the same ones previously used for this phage (Yuping et al. 2025).

For phage genome measurements two individual biological replicates with two technical replicates were measured. Quantification of phage genome amplification was performed by qPCR using two primer pairs targeting distinct regions of the phage genome (kz054 and kz241). Cq values from technical duplicates were averaged and phage DNA abundance was normalized to that of the bacterial genome by calculating ΔCq (Cq_phage gene_ − Cq*_rpoD_*). For each phage genomic region (kz054 and kz241), ΔΔCq values were subsequently calculated by subtracting the ΔCq at 0 min from the ΔCq at each time point within the same condition and biological replicate. Relative phage DNA abundance was calculated as 2^-ΔΔCq^ and represented on a log₂ scale (−ΔΔCq), thereby setting the phage DNA abundance of each condition at timepoint 0 minutes to zero. The −ΔΔCq values obtained for the two phage genomic regions were averaged within each biological replicate to obtain a single estimate of phage genome amplification relative to its initial abundance. Statistical significance was assessed independently at each time point using a one-way repeated-measures ANOVA followed by Dunnett’s multiple-comparisons test, comparing the Eleos WT and Eleos DM conditions to the control. The initial time point (0 min) was excluded from statistical analysis, as all values were set to zero by normalization. Adjusted P values below 0.05 were considered statistically significant.

For phage transcript levels, three individual biological replicates with three technical replicates were performed. For each biological replicate, Cq values from technical replicates were averaged after exclusion of undetermined values and identified technical outliers. Phage transcript abundance was normalized to that of the bacterial reference gene *rpoD* by calculating ΔCq (Cq_phage gene_ − Cq*_rpoD_*). For each phage gene, ΔΔCq values were subsequently calculated by subtracting the ΔCq of the control condition at 5 min post-infection from the ΔCq of each condition and time point within the same biological replicate. Relative transcript abundance was calculated as 2^-ΔΔCq^ and represented on a log₂ scale (−ΔΔCq), setting the control condition at 5 min post-infection to zero. Statistical significance was assessed on ΔCq values using a one-way repeated-measures ANOVA followed by Dunnett’s multiple-comparisons test, independently for each phage gene and time point, comparing the Eleos WT and Eleos DM conditions to the control. Adjusted P-values below 0.05 were considered statistically significant. All calculations, statistical analyses and graphical representations were performed in Python with scripts obtained from ChatGPT.

### Bacterial fluorescence microscopy

PAO1 strains transformed with either an empty vector (Control) or vectors expressing KlPn-I Eleos (Eleos WT) or KlPn-I Eleos sequence with eGFP fused to the N-terminus of LeoBC (eGFP-LeoBC) were imaged by epifluorescence microscopy using a Leica DMi8 inverted microscope. Overnight cultures were diluted 1/100 in LB and grown at 37°C until 0.2 OD_600_ before adding 5 mM MgSO_4_, 5 mM CaCl_2_ and 0.02% arabinose and incubated for further 30 minutes. In the meanwhile, 1% agarose pads were prepared in 25% LB and solidified in between microscope slides to have thin, regular pads that were cut into squares with a scalpel and deposited in clean slides. Different dye mixes were prepared depending on the application: for phage nucleus observation only 4’,6-diamidino-2-phenylindole, dilactate (DAPI, Invitrogen) was added at 0.5 µg/mL; for EPI vesicle observation both DAPI, same concentration as before, and MitoTracker Green FM (MT-G) (Invitrogen) at 0.05 µg/mL were added; and for co-localization imaging of eGFP-Eleos and EPI vesicle, only MitoTracker Deep Red FM (MT-DR) (Invitrogen) at 0.05 µg/mL was added. Phages at an MOI of 3 were added when indicated and images were taken at the stated time points. Images were processed with the Fiji software (Schindelin et al. 2012).

### Eleos proteins purification

EsCo-III and KlPn-I Eleos sequences were codon-optimized for bacterial expression and cloned by GenScript into pETDuet-1 plasmids with an N-terminal His-MBP tag fused to LeoBC and a C-terminal double Strep-tag in LeoA. These plasmids were transformed into *E. coli* Rosetta 2(DE3) pLysS (Novagen) (EsCo-III Eleos) or BL21(DE3) (Novagen) (KlPn-I) competent cells, which were selected with ampicillin (100 µg/mL). Transformed bacteria were grown in LB medium with the antibiotic at 37 °C and agitation until the optical density at 600nm reached 0.6. At this point, protein expression was induced with 0.5 mM of isopropyl β-D-1-thiogalactopyranoside (IPTG), and the culture was incubated at 16°C overnight. The bacteria were harvested by centrifugation at 6,000 g for 30 minutes at 4 °C, the pellets were resuspended in lysis buffer (20 mM Tris-HCl pH 8.0, 500 mM NaCl, 20 mM imidazole, 1 mM dithiothreitol (DTT) and 1 tablet of complete EDTA-free protease inhibitor (Roche)), sonicated and then spun at 50,000×g for 30 minutes. For LeoBC purification, the supernatant was loaded onto a HisTrap column (Cytiva) and washed with His-wash buffer (20 mM Tris-HCl pH 8, 500 mM NaCl, 20 mM imidazole, 1 mM DTT). LeoBC was eluted with a gradient of His-elution buffer (20 mM Tris-HCl pH 8, 500 mM NaCl, 500 mM imidazole, 1 mM DTT) and different fractions were collected. The fractions were analyzed by SDS-PAGE and Coomasie Blue staining, pooling together those with bands corresponding to LeoBC and LeoA. For LeoA purification, the flow-through of the immobilized metal chelate affinity chromatography (IMAC) step was loaded onto a Strep-Tactin® 4Flow® high capacity FPLC column (iba by Cube Biotech) and washed with Strep-wash buffer (100 mM Tris-HCl pH 8, 150 mM NaCl, 1 mM DTT). LeoA was eluted in one step with Strep-elution buffer (100 mM Tris-HCl pH 8, 150 mM NaCl, 2.5 mM desthiobiothin, 1 mM DTT). Both proteins were loaded separately onto a Superdex 200 Increase 10/300 GL size-exclusion column (Cytiva) in SEC buffer (10 mM Tris-HCl pH 8, 500 mM NaCl, 1 mM DTT). Purified proteins were flash frozen and kept at -70°C until use.

### Liposome preparation

Liposomes were prepared having the following composition to mimic the inner membrane of *E. coli* (Zerrouk et al. 2008): 75% phosphatidylethanolamine (PE), 20% phosphatidylglycerol (PG) and 5% cardiolipin (CL). A total of 1.5 mM of lipids was dissolved in 500 µL of a 4:1 chloroform:methanol mixture and dried in a SpeedVac for 2 hours with the V-Al program at 45°C. The dried lipids were then resuspended in 200 µL of 1xPBS buffer and freeze-thawn for 10 cycles in dry-ice and a 37°C water bath, followed by extruding using either 50 or 200 nm filters in a MiniExtruder Set kit (AvantiResearch). Liposomes were used for imaging the day after preparing.

### Liposome imaging

Liposome protein mixtures were prepared in 10 µL reactions with freshly done liposomes at 150 µM, 1.75 µM of LeoA and 1.75 µM of LeoBC. The liposome-only control contained liposomes at the same concentration. Samples were incubated for 60 minutes at room temperature before 4 µL were applied onto freshly glow-discharged Lacey grids with a carbon film (LC300Cu100 from EMR). Grids were blotted for 4 seconds after 5 seconds of wait time at 11°C and 100% humidity in a Vitrobot. Images were taken on a 200 kV Glacios microscope (Thermo Fisher Scientific) with a dose between 10-25 e^-^/Å^2^ and pixel size of 0.72 Å/pixel.

### *In situ* cryo-ET sample and data collection

Cryo-electron tomography was done on PAO1 strains transformed with either the empty vector (Control), EsCo-III Eleos (Eleos WT) or EsCo-III Eleos double catalytic mutant (Eleos DM). Overnight cultures were diluted 1/100 in LB and grown at 37°C until 0.6 OD_600_ before adding 5 mM MgSO_4_, 5 mM CaCl_2_ and 0.02% arabinose and incubated for further 30 minutes. One mL of cells were infected to an MOI of 3 and harvested at 15 mpi by centrifugation for 6000 g for 4 minutes at 4°C. Cell pellets were resuspended in 20 µL of 25% LB media before applying 3 µL into a freshly glow-discharged QuantiFoil R2/2 200 mesh Cu-C grids (Quantifoil) on both sides at 20mA during 1 minute. Grids were blotted for 8 seconds on one side only on a Vitrobot Mark IV (Thermo Fisher Scientific) after a 30 seconds wait at 4°C and 100% humidity. Grids were then mounted onto FIB Autogrid rings and C-clip (Nanosoft) for focused ion beam (FIB) milling in an Aquilos 2 microscope (Thermo Fisher Scientific). A sputtering step was first performed at 30 mA for 30 s, followed by deposition of an organometallic platinum layer via the Gas Injection System (GIS) for 40 s, and concluded by a second sputtering pass under identical conditions (30 mA, 30 s). Lamella thinning was then carried out automatically overnight using AutoTEM (Thermo Fisher Scientific) to a nominal thickness of ∼250 nm. A final manual polishing step was performed at a beam current of 49 pA with an additional milling angle of +0.5°. The resulting lamellae reached a thickness in the range of 150–200 nm. Tilt series of these lamellae were acquired on two 300 kV Titan Krios microscopes equipped with a Falcon 4i detector on dose-symmetric tilt series, one operating on SerialEM (Mastronarde 2005) (EMBL datasets, for Eleos WT and Eleos DM) and another one operating on Tomo5 (Pasteur datasets, for Control and Eleos WT). Tilt series were collected using SerialEM (EMBL datasets) and PACE-TOMO (Eisenstein et al. 2023), from −45° to +63° in 3° steps, at a nominal pixel size of 3.033 Å. Tilt series collected using Tomo5 (Pasteur dataset) from −45° to +45° in 3° steps at a nominal pixel size of 2.05 Å. Both datasets were acquired with a defocus range of −4 to −5 µm and a per-tilt dose of 4 e⁻/Å², yielding total doses of ∼148 e⁻/Å² (EMBL datasets) and ∼124 e⁻/Å² (Pasteur datasets).

### CryoET data processing

Data was processed with Warp version 2.0.0 (Tegunov and Cramer 2019) through SBGrid (Morin et al., 2013). EER frames were dose-fractioned by grouping 40 EER subframes per group. Patch-based motion correction and CTF estimation were performed. Stacks for alignment were generated and manually curated to remove tilts with too many contaminants. Clean stacks were aligned with AreTomo v1.3.4 (Zheng et al. 2022) using an effective alignment pixel size of 8 Å/pixel. Tomograms were reconstructed in WarpTools using a binned pixel size of 10 Å/pixel.

### Analysis of EPI vesicles in tomograms

Tomograms binned twice (20 Å/pixel) were used for inspection. Membranes were segmented with MemBrain-seg (Lamm et al., 2024; pretrained model v10 beta). Tomograms without usable cells or low quality were discarded, leaving 29 control, 40 Eleos WT (two data collections, pooled) and 39 Eleos DM tomograms, with 89, 107 and 78 cells, respectively. Inspection, cell outlining and vesicle curation were done in a custom Python tool built on napari (napari contributors, 2019; vesicletool, https://github.com/baris-gunduz/vesicletool).

#### Cells and cell tips

The cytoplasm of each cell was outlined automatically from the granular texture of ribosomes, and every outline was checked and corrected by hand at several heights through the lamella. The top and bottom of the lamella were taken from the z-profile of the tomogram, and cytoplasm volumes were obtained by extending the outlines through the lamella. For cells with a tip in view (control, 30; Eleos WT, 58; Eleos DM, 65), the tip and the cell axis were placed by hand.

#### Vesicles

The segmentation was split into connected pieces. Pieces smaller than 2,000 voxels were ignored, and pieces touching the tomogram edge and longer than 400 nm were assigned to the cell envelope. Vesicles were detected slice by slice as pieces whose membrane covered at least 80% of their outline or that enclosed a lumen, and detections of the same vesicle were merged. Every candidate was inspected and classified as intracellular, attached to the inner membrane, periplasmic or not a vesicle (including dense granules without a lipid bilayer). Only intracellular vesicles were analyzed: 75 in control, 49 in Eleos WT and 62 in Eleos DM tomograms. The outer diameter of each vesicle was measured on its segmented membrane.

#### Abundance, position and size

Vesicle volume was obtained by filling the vesicle membrane slice by slice, counting only voxels inside the cytoplasm of its cell, and abundance was calculated per tomogram as the total vesicle volume divided by the total cytoplasm volume. To measure position, each cell with a tip in view was divided into 10-nm slices perpendicular to its axis, and the vesicle area of each slice was divided by its cytoplasm area; distances reached by fewer than 75% of the cells of a group are marked in the figures. Vesicles at a distance higher than 600 nm were excluded. Vesicles were grouped by outer diameter into small (< 80 nm), in-between (80–150 nm) and large (≥ 150 nm); the limits were set at the edges of the gap in the control distribution.

#### Content

Vesicle content was manually curated and described. When clear density for ribosomes or DNA was observed this was noted. Not defined was assigned to vesicles where the content was not evident.

#### Statistics

Graphs and their corresponding statistical analyses were performed in Python using scripts generated by ChatGPT. Differences in vesicle outer diameter distributions were assessed using a two-sided, cluster-aware permutation test based on the Kolmogorov–Smirnov (KS) statistic. To account for potential non-independence between vesicles originating from the same tomogram, experimental group labels were randomly permuted at the tomogram level while preserving the vesicles within each tomogram. Statistical significance was determined using 100,000 permutations. Differences in the spatial distribution of vesicles relative to the cell tip were assessed using a cluster-aware permutation Kolmogorov–Smirnov test. Only vesicles for which the distance from the tip could be determined were included in the analysis. Differences in the proportion of vesicles displaying DNA-like luminal material were assessed using a two-sided cluster-level permutation test for differences in proportions, with 100,000 permutations performed at the tomogram level. The proportion of DNA-like vesicles was calculated relative to the total number of vesicles in each experimental condition, including vesicles with uncertain or unassigned luminal content.

#### Visualization

Tomogram panels were rendered in UCSF ChimeraX (Meng et al. 2023) with ArtiaX (Ermel et al. 2022), with an orthographic camera normal to the slice; tomograms are shown as 11-slice averages (10 Å/pixel). Membranes were segmented by hand in Amira (Thermo Fisher Scientific) or taken from MemBrain-seg and named and corrected by hand in napari, and smoothed 0.8 nm for display. DNA is the tomogram density (smoothed 2 nm, inverted) inside the DNA-containing region of each vesicle, outlined by hand or bounded by a sphere fitted to the vesicle membrane, shown at the isosurface enclosing one third of the region. Ribosomes are a low-pass-filtered ribosome map placed, for illustration, on dark ribosome-sized densities of the cytosol (difference of Gaussians; at least 25 nm apart and 14 nm from membranes) in random orientations. Phage capsid (EMD-39002) (Yang et al. 2024) and tail (EMD-67125) (Xiao et al. 2026) maps were low-pass filtered and fitted by hand.

### Human cell work Cell Culture

All cells were cultured at 37°C in a 5% CO_2_ atmosphere and listed in **Supplementary Table 5**. U2 osteosarcoma cells stably expressing ACE2 (U2OS-ACE2) were generated in the laboratory of Olivier Schwartz using the ACE2 expression construct. They were maintained in Dulbecco’s Modified Eagle Medium (DMEM) supplemented with 10% heat inactivated fetal calf serum (FCS), L-Glutamine (2 mM), streptomycin (100 µg/ml) and penicillin (100 U/ml).

### Expression constructs

Expression plasmids encoding for GIMAP6 and GIMAP5 were synthesised through Genscript and integrated in a pcDNA3.1(+) backbone and are the ones previously used (Cury et al. 2024). GIMAP5 and 6 were tagged with a flag tag and a HA tag at the N-terminus, respectively. pQCXIP_IFITM1-Flag, and pQCXIP_IFITM5-Flag were previously described (Lu et al. 2011).

### Viral strains

SARS-CoV-2 D614G (hCoV-19/France/GES-1973/2020, GISAID ID: EPI_ISL_414631) strain has been previously described (Planas et al. 2021). The JN.1 strain (hCoV-19/France/ HDF-IPP21391/2023) has been previously described (Planas et al. 2024).

### Transfection protocol and SARS-CoV-2 infection assays

U2OS-ACE2 cells were transiently transfected using Lipofectamine 3000 with pcDNA_GIMAP6-HA, pcDNA_GIMAP5-Flag, pQCXIP_IFITM1-Flag, pQCXIP_IFITM5-Flag according to manufacturer protocol. Transfection efficiency was measured by flow cytometry. Twenty-four hour post-transfection cells were infected with SARS-CoV-2 JN.1 or SARS-CoV-2 D614G. Cells were fixed 24 hours post-infection with 4% PFA for 30 min at room temperature (RT). In the following day, infected cells were determined by immunofluorescence staining and acquisition at the Opera Phenix as detailed in the next section.

### Immunofluorescence (LAMP1/EEA1 and infected cells)

To quantify colocalisation of GIMAP5 or GIMAP6 with the endosomal markers, cells were transiently transfected using Lipofectamine 3000 with pcDNA_GIMAP6-HA, pcDNA_GIMAP5-Flag and pQCXIP_IFITM1-Flag according to manufacturer protocol. 24 hours post transfection cells were cells were fixed 4% PFA and stained intracellularly with anti-HA conjugated with Alexa Fluor 647 (1:200, #26183-AF614, Invitrogen), anti-Flag conjugated with Alexa Fluor 647 (1:500, #637316, Biolegend), anti-LAMP1 (#H4A3, DSHB) or anti-EEA1 (#ab109110, Abcam) in PBS/BSA/Azide/0.05% Saponin. For the LAMP1 and EEA1 staining, primary antibody was followed by anti-mouse or anti-rabbit Alexa Fluor 488-conjugated Goat-anti-Mouse or Goat-anti-Rabbit Antibodies (Thermo Fisher Scientific, 1:500) for 1 h at RT and then by Hoechst at 1:10,000 for 10 min.

To quantify SARS-CoV-2 infected cells and GIMAP-Flag or GIMAP6-HA transfected cells, cells were fixed 4% PFA and stained intracellularly with anti-SARS-CoV-2 N (1 μg/ml) and either anti-Flag (1:500, #637316, Biolegend) or anti-HA (1:200, #26183-AF614, Invitrogen) respectively to detect GIMAP transfected cells.

All images were acquired on an Opera Phenix High-Content Screening System (Revvity). Areas positive for SARS-CoV-2 nucleocapsid (N) were segmented, and the mean fluorescence intensity within these areas was measured with SignalImageArtist High-Content Imaging and Analysis Software. Graphs and statistical analysis were done on Python using scripts provided by ChatGPT. Statistical differences between each experimental condition and the vector control were assessed using a two-tailed unpaired Student’s t-test with Welch’s correction for unequal variances.

### Flow cytometry

To assess the percentage of transfected cells, 24 hours post transfection cells were fixed 4% PFA and stained intracellularly with anti-HA conjugated with Alexa Fluor 647 or anti-Flag conjugated with Alexa Fluor 647 (1:200 and 1:500 respectively) in PBS/BSA/Azide/0.05% Saponin. Cells were washed twice with PBS and the results were acquired using an Attune Nxt Flow Cytometer (Life Technologies). Analysis was performed with FlowJo 10.10.0.

### TRAFAC phylogeny and comparative annotation

#### Family sampling and alignment

Nineteen TRAFAC families were each represented by 50 proteins (950 in total), drawn from curated per-family pools of UniProt accessions with AlphaFold Database models and including LeoA and LeoBC. G domains were cropped by TM-align against a single reference (human HRas, residues 1–166) (Y. Zhang and Skolnick 2005), aligned with MAFFT (Katoh et al. 2019) and trimmed with ClipKIT in gappy mode (g=0.9) (Steenwyk et al. 2020). Four partitions were used: amino acids, G-domain 3Di states, and 3Di states of the helical stalk and of the GBP C-terminal domain (2,220 sites, 47.6% missing data). 3Di states were taken from whole-chain Foldseek matches (van Kempen et al. 2024).

#### Phylogenetic inference and support

A maximum-likelihood tree was inferred with IQ-TREE v3.1.0 under an edge-linked partitioned model (LG+R5 for amino acids; Q.3Di.AF with +I+R3 for the G-domain 3Di partition and +F+G4 for the stalk and GBP C-terminal partitions), with each family constrained to be monophyletic, 1,000 ultrafast bootstrap and 1,000 SH-aLRT replicates. Family monophyly was imposed by this constraint and is therefore not a result of the tree. Two controls were run on the same alignment: one inference without the constraint, and 100 replicates in which five members per family were redrawn (95 tips, ten searches each) and collapsed to their 19 family tips. A family-level branch is reported as supported when UFBoot ≥ 90 in the 950-protein tree and the branch is present in at least 50 of the 100 replicates; branches meeting one criterion, or neither, are marked separately (Figure 4A).

#### Comparative annotation

Membrane association was scored as a hydrophobic segment C-terminal to the G domain, predicted with Phobius v1.01 (Käll et al. 2004), TMHMM v2.0C (Krogh et al. 2001) and DeepTMHMM v1.0 (Hallgren et al. 2022) and accepted when at least two of the three agreed. Each family is summarised as the fraction of its 50%-identity clusters (MMseqs2, --min-seq-id 0.5 -c 0.8) and classed as uniformly (≥ 80%), partly (5–80%) or essentially not (< 5%) anchored. Heterotypic assembly, tandem-array organization, defense role and domain of life were taken from the literature, one source per cell (**Supplementary Table 2**, **Figure 4B**).

#### Structural comparison and conservation

Pairwise superpositions were computed with TM-align on G domains trimmed to their minimal span, each reported alongside matched references (a within-family pair, a tree neighbour on each side, and an unrelated branch) to establish the baseline similarity expected between canonical G domains. Per-residue conservation of the LeoA G domain (residues 56–269) was computed as 1 − H/log₂(20), where H is the Shannon entropy of the alignment column, over a MAFFT G-INS-i alignment of that domain with 10 LeoA orthologues and the human GIMAPs, and rendered on the structure in UCSF ChimeraX v1.11.1 (**Figure 4C**).

### Resource availability

Raw data related to this manuscript is available for download on Zenodo: https://zenodo.org/records/25068908. A Vesicle explorer tool to visualize every EPI vesicle in this study is also available for download on Zenodo: https://zenodo.org/records/25014134.

### Declaration of generative AI and AI-assisted technologies in the manuscript preparation process

During the preparation of this work, the authors used Claude (opus 5 and opus 5.5) in order to help with literature review used in **Figure 4B** and **Supplementary Table 2**. The authors reviewed and edited the content as needed and take full responsibility for the content of the published article. For generating the scripts for plotting graphs and grammar correction, ChatGPT (GPT-6.2 model) was used.

## Acknowledgements

A.H.d.V., H.V., M.H., A.K., R.B., A.J., R.L., J.C. and A. Berheim. were supported by the ERC Starting Grant (PECAN 101040529), grant “Impact Santé” supported by Agence Nationale de la Recherche under France 2030 (ANR-24-RRII-0005) on funds administered by INSERM, as well as under the program France 2030 launched by the French Government (ANR-10-IDEX-0001-02 PSL), the ValleeFoundation and core funding from the Pasteur Institute. A.H.d.V. received funding from the European Union’s Horizon 2020 research and innovation programme under the Marie Skłodowska-Curie Actions grant agreement No 101151697 and Human Frontier Science Program Long-Term Fellowship LT000454/2021-L. This work has been funded through a Postdoc Seed-Grant from the Institut Pasteur awarded to A.H.d.V and I.F.. A. Bezault, B.G., B.C.C. and A. Briegel were supported by core funding from the Pasteur Institute. This work benefited from access to the Electron Microscopy and Cryo-CLEM at EMBL Heidelberg (Imaging Centre), an Instruct-ERIC centre. Financial support was provided by Instruct-ERIC (PID 41279). We would like to thank Georg Wolff and Anna Steyer for FIB-milling and cryo-ET data collection of some of the datasets (EMBL Imaging Centre). The authors acknowledge access to the Titan Krios and Aquilos instruments at the NanoImaging Core of the Institut Pasteur. The NanoImaging Core was created with the help of a grant from the French Government’s Investissements d’Avenir program (EQUIPEX CACSICE - Centre d’analyse de systèmes complexes dans les environements complexes, ANR-11-EQPX-0008). We acknowledge SOLEIL and the French EQUIPEX+ France Cryo-EM (ANR-21-ESRE-0046) for provision of cryo-EM facilities. This work benefited from the cryo-EM platform of I2BC supported by the French Infrastructure for Integrated Structural Biology (FRISBI) [ANR-10-INSB-05-05]. We would like to thank Isabelle Staropoli and Florence Guivel-Benhassine for help with experiments with human cells. We would like to acknowledge the laboratories of Eduardo Rocha, David Bikard and Laurent Debarbieux (Institut Pasteur) and Anne Chevallereau (MMSB) for sharing strains and plasmids necessary for this study. We thank members of the MDM lab for their useful comments on earlier versions of the manuscript.

## Author contributions

A.H.d.V. conceived the project, designed and performed experiments, and wrote the manuscript. C.P.B. performed human cell experiments, supervised by O.S. H.S. collected EM data and contributed to the design of EM experiments. A.B. collected EM data. B.G. helped in cryo-ET data processing with input from B.C.C, under the supervision of A. Briegel. I.F. purified Eleos proteins. H.V. performed the bioinformatic analysis of Eleos with input from J.C.. M.H. performed the bioinformatic analysis of TRAFAC GTPases. A.K., R.B., A.J. and R.L. contributed to execution of bacterial experiments. M.L. performed bacterial experiments, supervised by J.B.-D. A. Bernheim supervised the project, designed experiments, and wrote the manuscript. All authors edited the manuscript.

## Supplementary Figures

**Figure S1.**
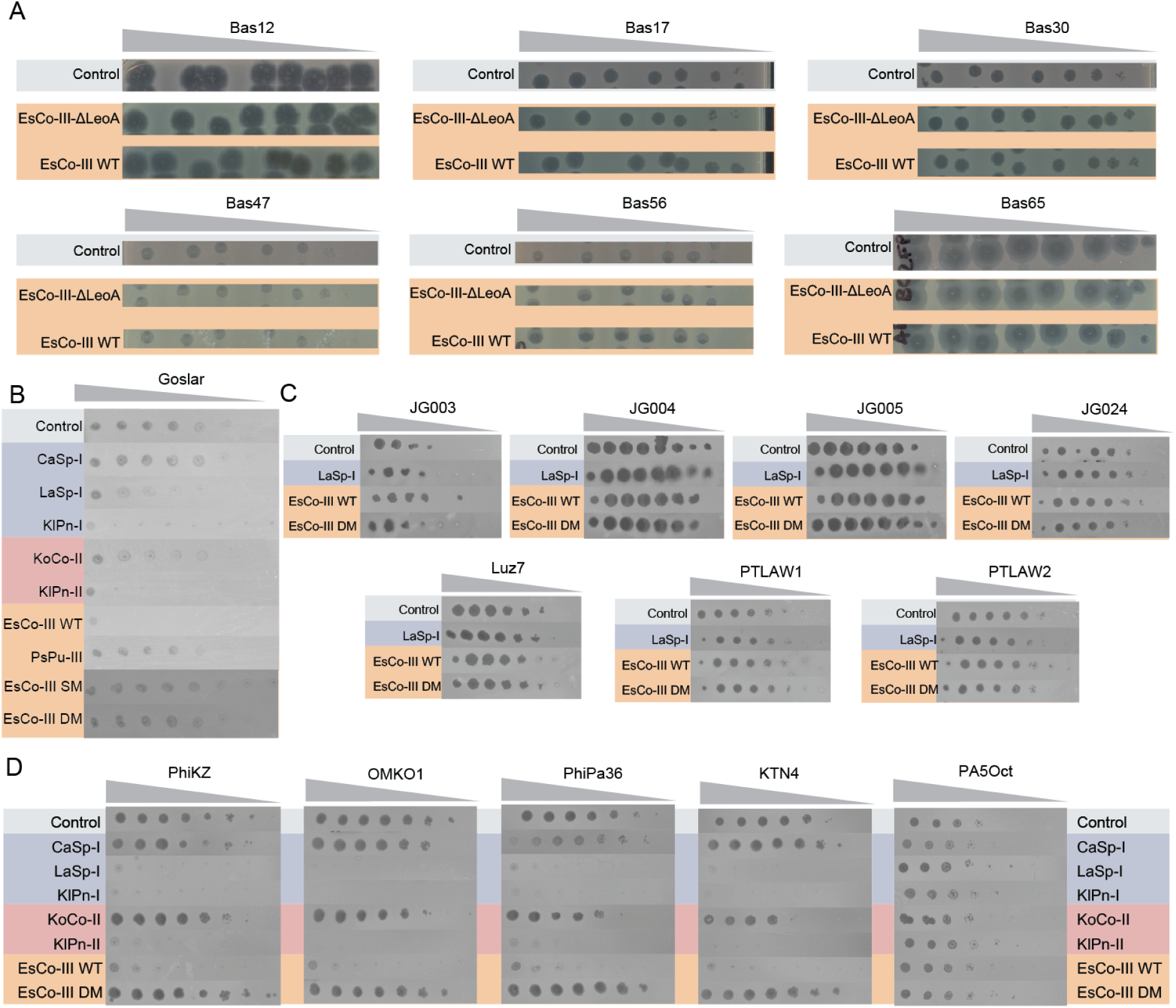
Eleos protects diverse bacteria specifically against jumbo phages, related to Figure 1**. (A)** Examples of plaque assays of Eleos expressed in *E. coli* against the BASEL collection (Maffei et al. 2021). EsCo-III-ΔLeoA stands for a construct lacking LeoA. **(B)** Examples of plaque assays of Eleos expressed in *E. coli* against jumbo phage Goslar. SM stands for single mutation of the catalytic site of LeoA (LeoA-K66A) and DM for a double mutation of the catalytic site of LeoA (LeoA-K66A) and LeoC (LeoC-K89A). **(C)** Examples of plaque assays of Eleos expressed in *P. aeruginosa* against different regular sized *Pseudomonas* infecting phages. **(D)** Examples of plaque assays of Eleos expressed in *P. aeruginosa* against different *Pseudomonas* infecting jumbo phages, nucleus forming ones (PhiKZ, OMKO1, PhiPa36 and KTN4) or group 2 (PA5Oct).

**Figure S2.**
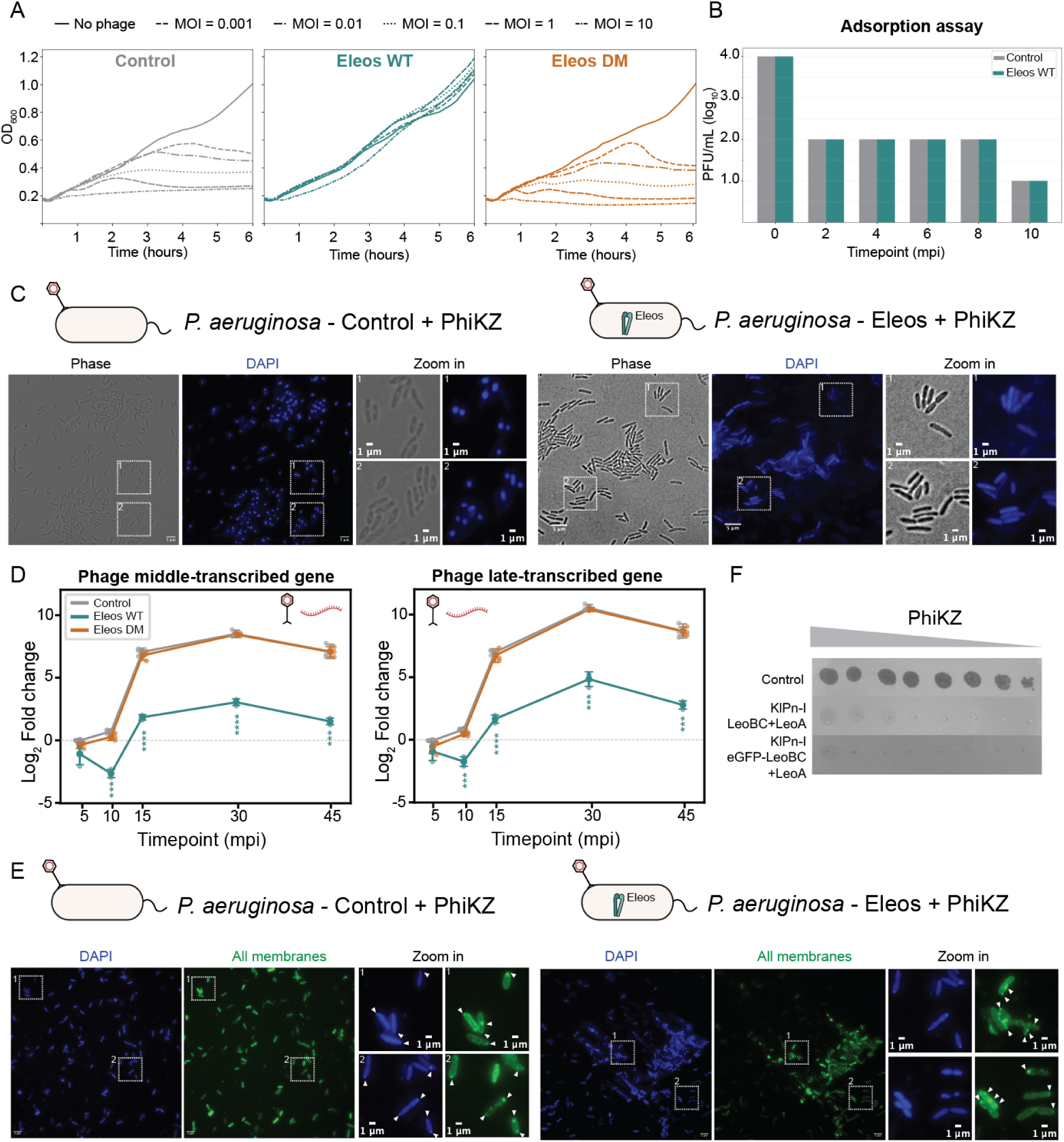
Eleos halts jumbo phage infection at the EPI vesicle level, related to Figure 2**. (A)** *P. aeruginosa* PAO1 growth curves (OD_600_) transformed with an mRFP1 expressing vector (Control), a vector containing Eleos WT or a GTPase-dead double catalytic mutant (Eleos DM) infected with PhiKZ phage at the indicated MOIs compared to the uninfected cultures. **(B)** Phage adsorption assay, free unbound phages from the supernatant of *Pseudomonas* transformed with an mRFP1 expressing vector (Control) or an Eleos containing vector (Eleos WT) were titered on the WT PAO1 strain. **(C)** Microscopy images showing PAO1 cells transformed with an empty vector (left) or an Eleos-expressing vector (right) imaged 45 mpi with PhiKZ at an MOI of 3. Phase contrast and DAPI stained DNA (blue) images are shown. Zoom in regions are indicated by a dashed white box. **(D)** Phage middle and late transcript levels as measured by RT-qPCR. Three independent experiments are shown. Individual values are shown in light colors while the mean is in dark color (±SD). Statistical significance was assessed on ΔCq values using a one-way repeated-measures ANOVA followed by Dunnett’s multiple-comparisons test for each gene and time point. Eleos WT and Eleos DM were individually compared with the control condition. Adjusted P-values are indicated as follows: P < 0.05 (*), P < 0.01* (**), P < 0.001 (***), and P < 0.0001 (****). **(E)** Fluorescence microscopy images showing DAPI stained DNA (blue) or all the membranes (MT-G, in green) in PAO1 cells transformed with an empty vector (left) or an Eleos-expressing vector (right) imaged 15 mpi with PhiKZ at an MOI of 3. Zoom in regions are indicated by a dashed white box. White arrows indicate the foci of EPI vesicles at the poles of the cells. Scale bars are 5 µm for the zoom out images and 1 µm for the zoom in. **(F)** Plaque assay showing that the eGFP-fused Eleos construct (KlPn-I eGFP-LeoBC+LeoA) still retains antiviral activity when compared to the WT (KlPn-I LeoBC+LeoA).

**Figure S3.**
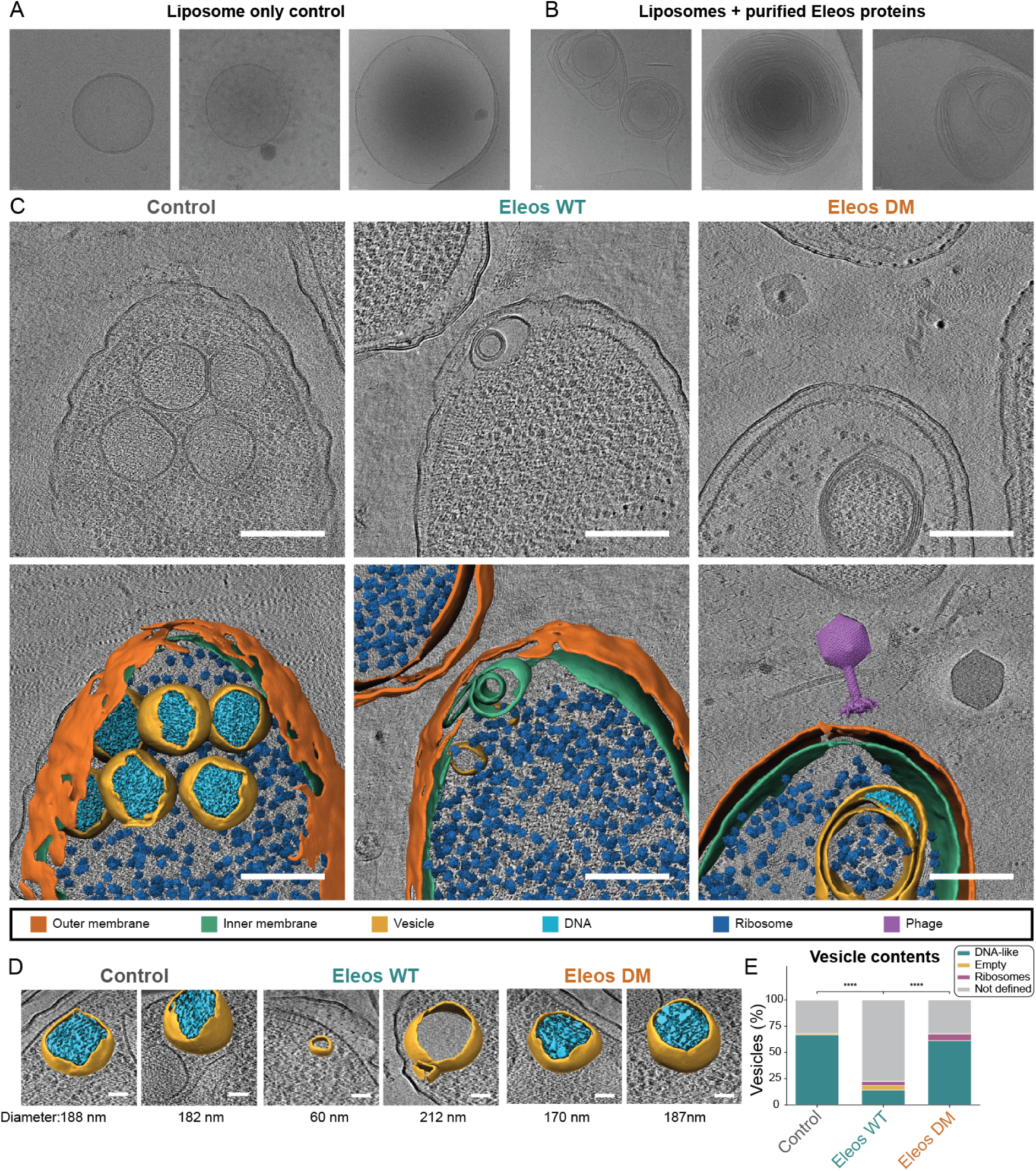
Eleos causes a structural collapse of the EPI vesicle to halt phage infection, related to Figure 3. **(A)** Representative images of liposomes from the control condition. (**B**) Representative images of multilamellar and polyfaceted liposomes after incubation for 60 minutes with purified Eleos proteins. (**C**) (Top) Tomographic slices (5-slice average, 10 Å/pixel) through a control cell (empty vector), an Eleos-expressing cell (Eleos WT) and one double-mutant catalytic dead Eleos-expressing cell (Eleos DM). (Bottom) The same views with the segmentation rendered in 3D (color key below): outer membrane, inner membrane and vesicles. Ribosomes (blue) are a low-pass-filtered ribosome map placed at random positions and orientations in the segmented cytoplasm, at a fixed spacing, for illustration only. The phage (purple) is low-pass-filtered capsid and tail maps fitted by hand to the phage visible in the tomogram. Scale bar, 200 nm. (**D**) Intracellular vesicles from control, Eleos WT and Eleos DM cells: tomographic slice through the centre of each vesicle with its segmented membrane rendered in 3D (gold), viewed at 35° from the slice normal so that the membrane above the slice is seen in perspective. All vesicles are at the same scale; their diameter is shown under their image. Scale bars, 50 nm. (**E**) Quantification of the vesicle content across tomograms of Control, Eleos WT or Eleos DM conditions. Stacked bars represent the relative proportions of vesicles according to their luminal content. Statistical significance was assessed for the proportion of vesicles containing DNA-like material using a two-sided cluster-aware permutation test (100,000 permutations at the tomogram level): P < 0.0001 (****).

**Figure S4.**
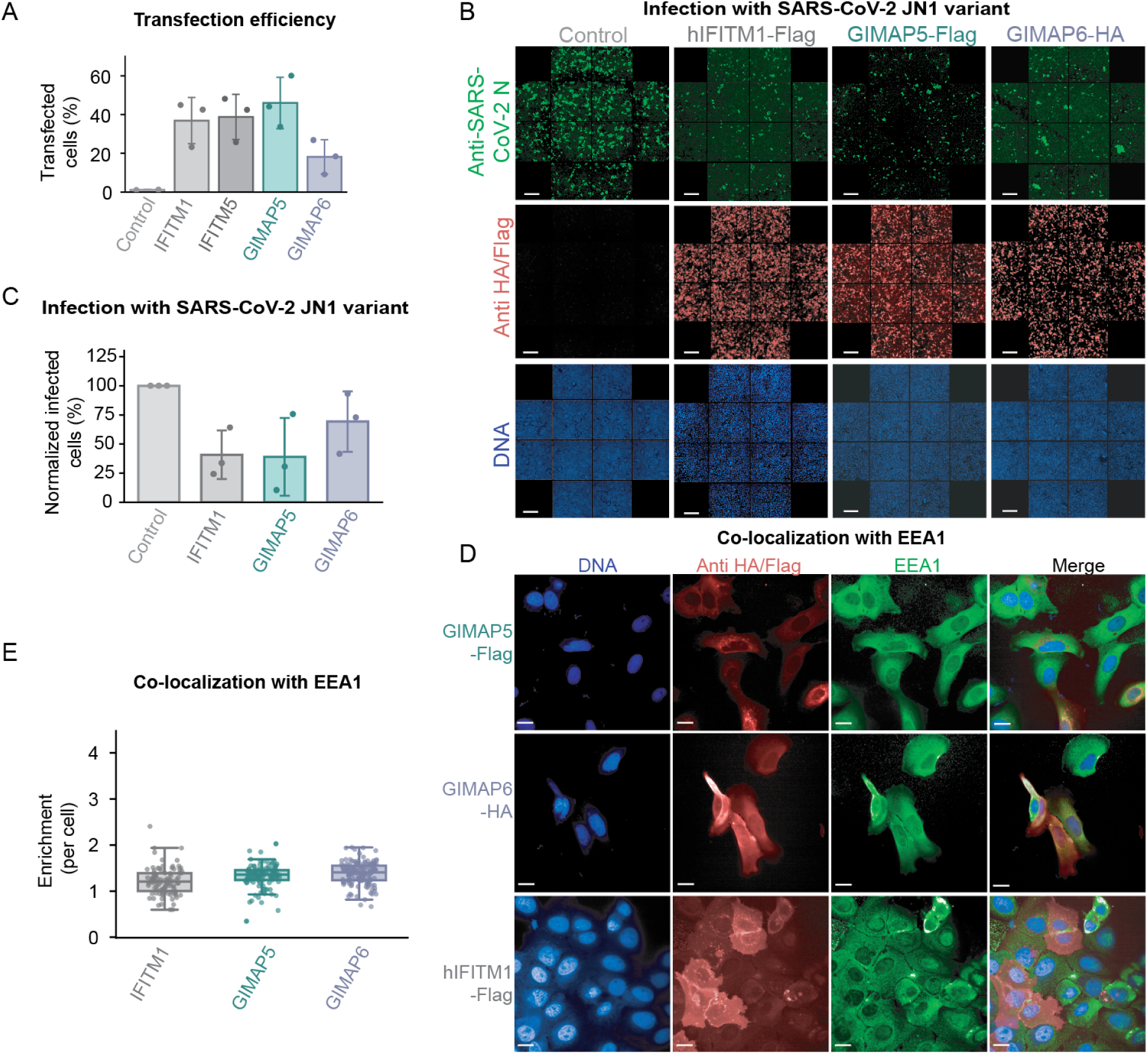
GIMAPs and Eleos belong to an evolutionarily diverse family of GTPases, related to Figure 4. (**A**) Transfection efficiency of the different GIMAP plasmids used in this study measured by flow cytometry. Bars represent the mean of three independent experiments; dots represent independent replicates (±SD). (**B**) Immunofluorescence images of GIMAPs or IFITM1 (red) activity against SARS-CoV-2 JN-1 variant (green). Nuclei are stained with Hoechst 33342 (blue). Scale bar 500 µm. (**C**) Quantification of the antiviral activity of GIMAPs against SARS-CoV-2 JN-1 variant. Bars represent the mean of three independent experiments; dots represent independent replicates (±SD). (**D**) Immunofluorescence images of GIMAPs co-localization with early endosomal marker EEA1. Nuclei are stained with Hoechst 33342 (blue). Scale bar 20 µm. (**E**) Quantification of the localization of GIMAPs with early endosomal marker EEA1. Boxplots show the median and interquartile range (25th–75th percentiles), with whiskers extending to 1.5 times the interquartile range of three independent experiments; dots represent biological replicates.

